# Methodological approach for the accurate identification of specific viral RNA ligands of RIG-I-like receptors

**DOI:** 10.64898/2026.12.22.776061

**Authors:** Rachel Legendre, Hugo Varet, Deniz Uresin, Claudia Chica, Anastassia V. Komarova

**Author notes:** These authors contributed equally as co-last authors (Claudia Chica, Anastassia V. Komarova).

## Abstract

RIG-I-like receptors (RLRs) play a major role in sensing viral infection to initiate and modulate antiviral immunity. The RLR family comprises three RNA helicases, RIG-I, MDA5 and LGP2, that interact with specific signatures of viral RNA molecules in the cytoplasm and trigger the innate immune response. Using a ribonucleoproteomic approach in combination with RNA sequencing, we investigate the viral RNA ligands of each RLR. Current methods for analysing high-throughput sequencing (HTSeq) data from low-abundance, protein-specific RNA populations have limited sensitivity and specificity. To overcome these challenges, we developed a refined approach combining sliding window coverage calculation, Trimmed Mean of M-values (TMM) normalisation and coefficient of variation filtering to ensure unbiased and robust quantification of ligand binding. To demonstrate that our method reduces technical biases, we performed a simulation study reproducing multiple library size imbalance scenarios. Additionally, we applied the method to three viruses whose RLR binding profiles have been previously characterised and showed that it provides an accurate and broadly applicable protocol for RLR-specific RNA binding quantification. This method opens new perspectives for the systematic characterisation of RNA—protein interactions beyond the RLR—viral RNA paradigm.

## Introduction

RIG-I-like receptors (RLRs) are a family of cytoplasmic pattern recognition receptors (PRRs) that play an essential role in the innate immune response to viral infection. They recognise RNA in infected cells and trigger signalling pathways that lead to the production of type I/III interferons (IFNs) and other pro-inflammatory cytokines, which are essential for controlling viral replication and spread, as well as for priming the adaptive immune response (Yoneyama et al., 2024; Schlee and Hartmann, 2016). The RLR family consists of three members, RIG-I, MDA5, and LGP2, each of which recognises partially overlapping but distinct forms of viral RNAs (Kasumba and Grandvaux, 2019). RIG-I primarily recognises short, blunt-ended double-stranded RNA (dsRNA) with a 5’-triphosphate or 5’-diphosphate end (Yoneyama et al., 2024; Cieslicka et al., 2026; Van Huizen and Gack, 2025). In contrast, MDA5 recognises longer dsRNA, independently from the 5’ end structure. LGP2 has been suggested to share RIG-I’s ligand preference for blunt dsRNA molecules independently from the 5’ phosphate groups. Although LGP2 lacks the ability to directly initiate signalling, it is thought to modulate the activity of RIG-I and MDA5, thereby refining the immune response (Pippig et al., 2009; Satoh et al., 2010; Bruns and Horvath, 2015; Sanchez David et al., 2019; Kurihara et al., 2026). Previous studies have highlighted the importance of these receptors in sensing viral RNA for shaping the early antiviral response (Yoneyama et al., 2024; Schlee and Hartmann, 2016). However, specific natural RNA ligands of RLR still need to be determined for a large number of circulating RNA viruses. Thus, the characterisation of the viral RNA ligands specifically recognised by RLRs to initiate immune signalling is fundamental. Earliest studies on 5’-triphosphorylated RIG-I ligands were performed in the context of negative-sense RNA virus infections through immunoprecipitation of RIG-I from infected cells or cells transfected with in vitro transcribed 5’-triphosphorylated RNA (Rehwinkel et al., 2010; Pichlmair et al., 2006; Hornung et al., 2006). To our knowledge, Baum et al. were the first to combine RLR immunoprecipitation with high-throughput sequencing (HTSeq) to characterise RIG-I-bound RNA from Sendai virus- and influenza virus infected cells (Baum et al., 2010). Using endogenous RIG-I immunoprecipitation from virus-infected cells, RNA extraction from RIG-I/RNA complexes and HTSeq, this study characterised for the first time natural RIG-I-specific ligands. Immunoprecipitation of Green fluorescent protein (GFP) was used as a negative control to exclude the non-specific binding. Due to the limitations in sequencing and analysis at that time, Baum et al. performed unstranded sequencing and lacked a normalisation to control for sequencing biases, such as differences in library size, sequencing depth variations, or technical variations between samples that could affect the relative abundance of mapped reads. Subsequently, Runge et al. employed Photoactivatable-Ribonucleoside-Enhanced Cross linking and Immunoprecipitation (PAR-CLIP) coupled with HTSeq to detect viral ligands on endogenous RIG-I and MDA5 upon infection with measles virus (MeV) (Runge et al., 2014). They determined the relative sequence abundance at each position on the genomic segment and calculated the average RLR/GFP ratio over a dynamic window of 200 nucleotides. As in Baum et al. (2010) anti-GFP antibodies were used to immunoprecipitate the negative control RNA. However, they did not use any normalisation method to correct for library size differences. Further studies assessing characterisation of RLR ligands in infected cells used comparable immunoprecipitation protocols. Jiang et al. and Deddouche et al. used cells transiently transfected with FLAG-tagged RIG-I or 3xFLAG tagged LGP2, respectively, followed by anti-FLAG immunoprecipitation, employing anti-IgG negative controls (Jiang et al., 2021; Deddouche et al., 2014). Deddouche et al. further performed stranded deep sequencing, mapping reads to both the positive-sense EMCV genome and anti-sense RNA. As an alternative to immunoprecipitation, we have previously developed the RLRs affinity purification approach using One-STrEP-tagged RLR-overexpressing cell lines. This ribonucleoproteomic (RNP) approach uses three cell lines expressing One-STrEP-tagged RLRs (ST-RLR cells) and a negative control cell line expressing One-STrEP-tagged mCherry (ST-CH cell line). RNA affinity-purified from ST-CH cells accounts for non-specific binding during the pull-down, enabling normalisation. Using this approach, we have purified RLR-specific ligands from MeV and Chikungunya virus infected cells and performed their strand-specific sequencing. The RNA molecules co-purified with RIG-I, MDA5, and LGP2 were compared to One-STrEP-tagged mCherry negative control (Sanchez David et al., 2016). This early study has validated that One-STrEP-tagged RLRs affinity purification approach offers enhanced capabilities for characterising and comparing non-self RNA signatures sensed by RIG-I, MDA5, and LGP2 using the same biochemical protocol across diverse RNA viruses (both negative- and positive-sense) (Sanchez David et al., 2016). In Sanchez et al. study, we employed a position-centric statistical analysis where the first nucleotide position of each aligned read serves as an individual feature. Differential analysis was performed between RNA co-purified with RLRs and mCherry on one hand, and between total RLRs and mCherry RNAs from the same experiment on the other hand, using DESeq2. Positions were considered as significantly enriched in RLR-associated samples when their adjusted p-value was lower than 0.05 after Benjamini-Hochberg correction (Sanchez David et al., 2016). This comprehensive statistical framework allowed the unbiased, genome-wide characterisation of RLR-RNA interactions with high confidence. However, the position-centric statistical analysis could potentially miss biologically relevant, low-abundance interactions that do not reach the threshold for statistical significance. Moreover, our One-STrEP-tagged RLRs affinity purification protocol extracts the full-sized RLR ligands and not simply RLR-binding fragments that makes the position-based matrix NGS data analysis less appropriate than the feature-based one. Thus, RLR-ligands HTSeq data analysis should normalise viral RNA sequences rather than the viral genome positions. We next introduced a new ratio to calculate the fold enrichment of RLRs (or RLR binding) from affinity purification (pull-down) experiments (Chazal et al., 2018; Vabret et al., 2022; Aouadi et al., 2024). By-position coverage from RNA samples purified on RLRs (RIG-I and MDA5) was divided by the corresponding coverage from total RNA. Then the RLR pull-down/RLR total ratio was controlled using the same ratio from mCherry as background. Moreover our RNA samples led to generation of multiple HTSeq libraries. Therefore, additional normalisation steps must be integrated in RLR-ligands data analysis to consider library size sequencing biases. Here, we used recent data from Üresin et al. (2026) with RLR-ligands purified from Influenza A virus (IAV)-infected cells to develop an improved analytical method for characterisation of RLR-RNA interactors. Our refined approach combines three complementary strategies: sliding window-based coverage quantification, Trimmed Mean of M-values (TMM) normalisation for library size correction, and variability-based replicate filtering to ensure robust identification of accurate RLR-specific binding sequences. We show that TMM robustness to outliers is particularly advantageous given the highly variable coverage patterns observed across viral genomes (Chen et al., 2025). To evaluate the robustness of the normalisation to deal with strong library size effects, we conducted a benchmark using controlled conditions and a Monte Carlo simulation approach. Our results demonstrate that our normalisation strategy successfully mitigates library size artefacts while maintaining biological signal integrity, enabling accurate RLR binding prediction without introducing systematic biases.

## Results

### Experimental design

To characterise the viral RNA ligands that trigger RLRs signalling during viral infection, we utilised our RNP approach based on the affinity purification of tagged RLRs coupled with HTSeq and performed simultaneously with functional validation of specific RLR-ligands immunostimulatory activity. We used previously established and validated single clone stable HEK293 cell lines expressing One-STrEP-tagged RLRs (LGP2, MDA5, and RIG-I), with a mCherry-expressing cell line serving as a negative control (Sanchez David et al., 2016; Chazal et al., 2018; Vabret et al., 2022; Aouadi et al., 2024; Noy et al., 2026; Üresin et al., 2026). For each cell line, both total RNA and bead RNA (pull-down) were purified across three independent biological replicates. We first perform a functional validation of RLR-specific RNA ligands by assessing their ability to stimulate type-I IFN signalling in a reporter cell line before sequencing. This step determines which of the three RLRs (RIG-I, MDA5 and/or LGP2) are involved in sensing the virus under study. Next, upon HTSeq, total RNA samples provide a baseline reference for all RNA molecules present in the cells (from both host and virus), while bead RNA samples capture the subset of RNA sequences specifically interacting with the tagged RLR. In this study, we further refined the analysis of the RLR RNP experimental data previously obtained and published using influenza A virus (IAV), H1N1 strain, as our infection model (Üresin et al., 2026). IAV is an enveloped virus characterised by a segmented negative-sense single-stranded RNA genome. The IAV genome consists of 8 negative-sense RNA segments: PB2, PB1, PA, HA, NP, NA, M, and NS. During influenza virus replication, three major RNA species are synthesised: negative-sense viral RNA (vRNA), positive-sense complementary RNA (cRNA), and viral mRNAs. Our RLR HTSeq dataset includes 24 samples: three biological replicates for each of the three RLRs and the negative control mCherry samples total and pull-down. The HTSeq libraries’ size ranged from 7 to 50 million reads. The viral coverage for these dual (host-pathogen) RNAseq sequencing experiments depends on the presence of the host but also on the specific characteristics of the infectious process. This dataset includes a wide range of reads mapped to the viral genome: 65-80% -for total and 20-40%-for bead samples with viral genome coverage varying from 11,000X to 118,000X.

### Characterising the viral RLR-specific ligands

Following sequencing, quality control and mapping against the viral genome, we computed the coverage per genomic position for each sample (Figure 1A). For each RLR (LGP2, MDA5 and RIG-I), we then calculated the RLR binding defined as the mean ratio of the bead coverage per replicate divided by the corresponding total RNA coverage, and the mean ratio of the mCherry control samples (Chazal et al., 2018):

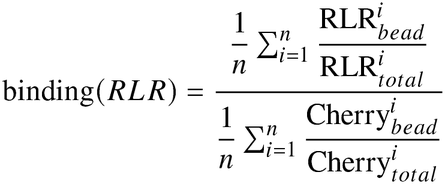

where *n* is the number of independent biological replicates, and *RLR^i^_bead_* and *RLR^i^_total_* denote the coverage obtained from the bead and total fractions of the same biological replicate *i*. The pairing is therefore preserved at the level of the ratio: a bead sample is never compared to the total RNA of another replicate.

**Figure 1.**
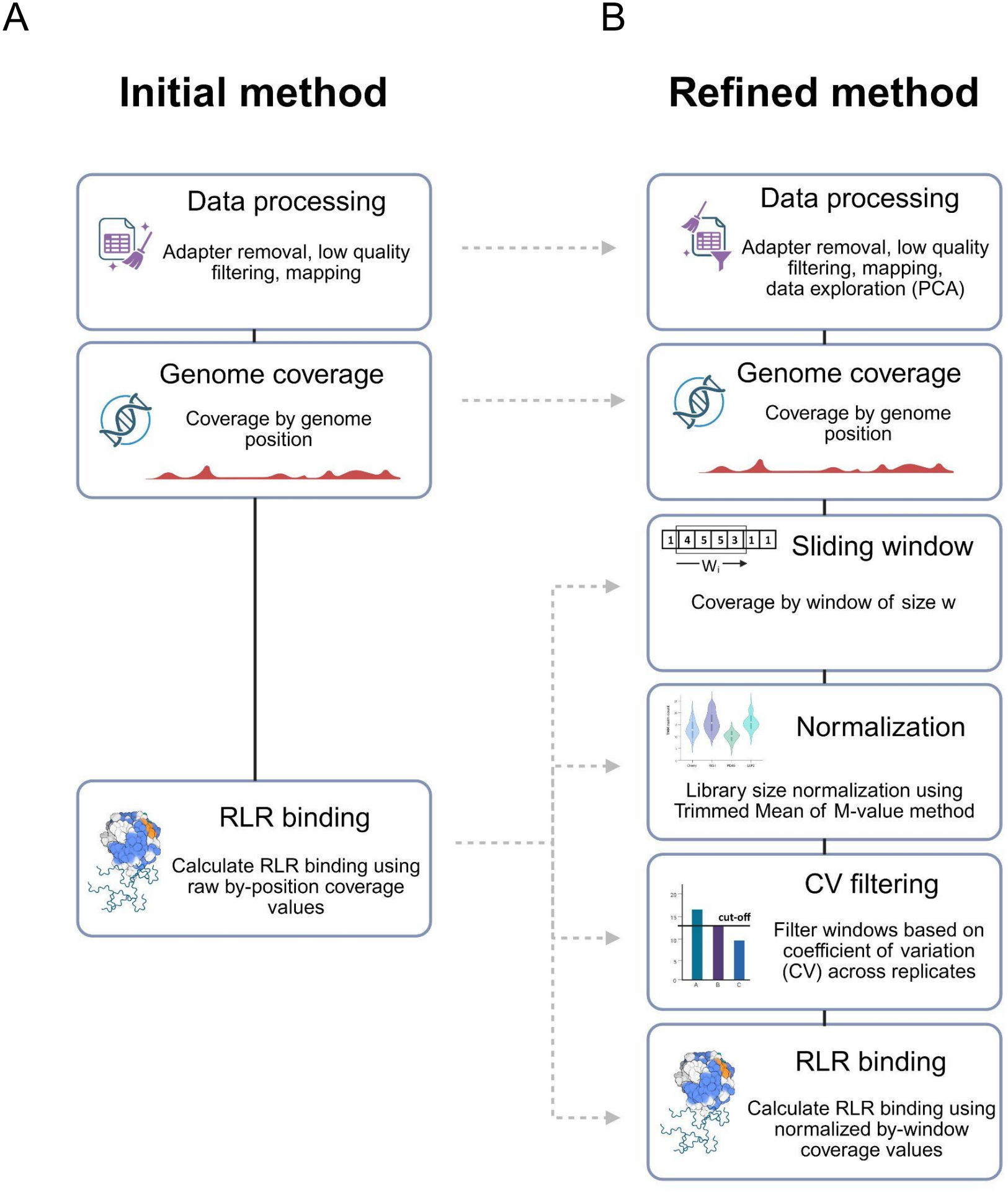
Stepwise refinement of the analytical pipeline. **(A)** Initial analytical pipeline for RLR (RIG-I-like receptors) binding detection, illustrating the data processing steps. **(B)** Refined analytical pipeline incorporating three additional key improvements over the initial method prior to RLR binding score calculation.

To visualise viral RNA-RLR interactions across the entire IAV genome, we adopted a full-length genome representation by concatenating the 8 viral segments as they are found in the genome annotation file: NP, PB2, HA, M, NA, NS, PA, PB1. This ordering is arbitrary and serves for display purposes only. For each segment, the positive and negative strands are displayed separately, as they correspond to distinct viral RNA molecules which differ in abundance and expected recognition by RLRs.

Figure 2A presents a typical visualisation of these RLR binding profiles using this initial analytical approach (schematised in Figure 1A). The solid lines represent the mean RLR binding score across three biological replicates at each genomic position, while the shaded areas indicate the variability range (minimum to maximum values) between the three biological replicates. This representation allows us to identify specific genomic regions enriched for RLR binding and to compare interaction patterns across different RLRs and viral segments. We considered an interaction to be relevant when the RLR binding score exceeded 2 as described in Chazal et al. (2018). Using this initial protocol for data analysis, we partly confirmed previous findings (Baum et al., 2010). Indeed, we detected RIG-I interactions with the NS and M segments on the negative strand (1.5- and 2-fold enrichment) and with the 5’ and 3’ regions of PB1 and PA (Figure 2A). However, this analysis also produced unexpected signals: MDA5 binding across the entire positive strand (3- to 5-fold enrichment). These results contradicted our functional data, since MDA5-specific RNA extracted from cells infected with the H1N1 virus showed no stimulatory activity (Üresin et al., 2026). This prompted us to additionally control the specificity of the MDA5 binding to viral RNA sequences and address the sources of coverage variability that could explain these potential false-positive signals in our HTSeq data analysis protocol.

**Figure 2.**
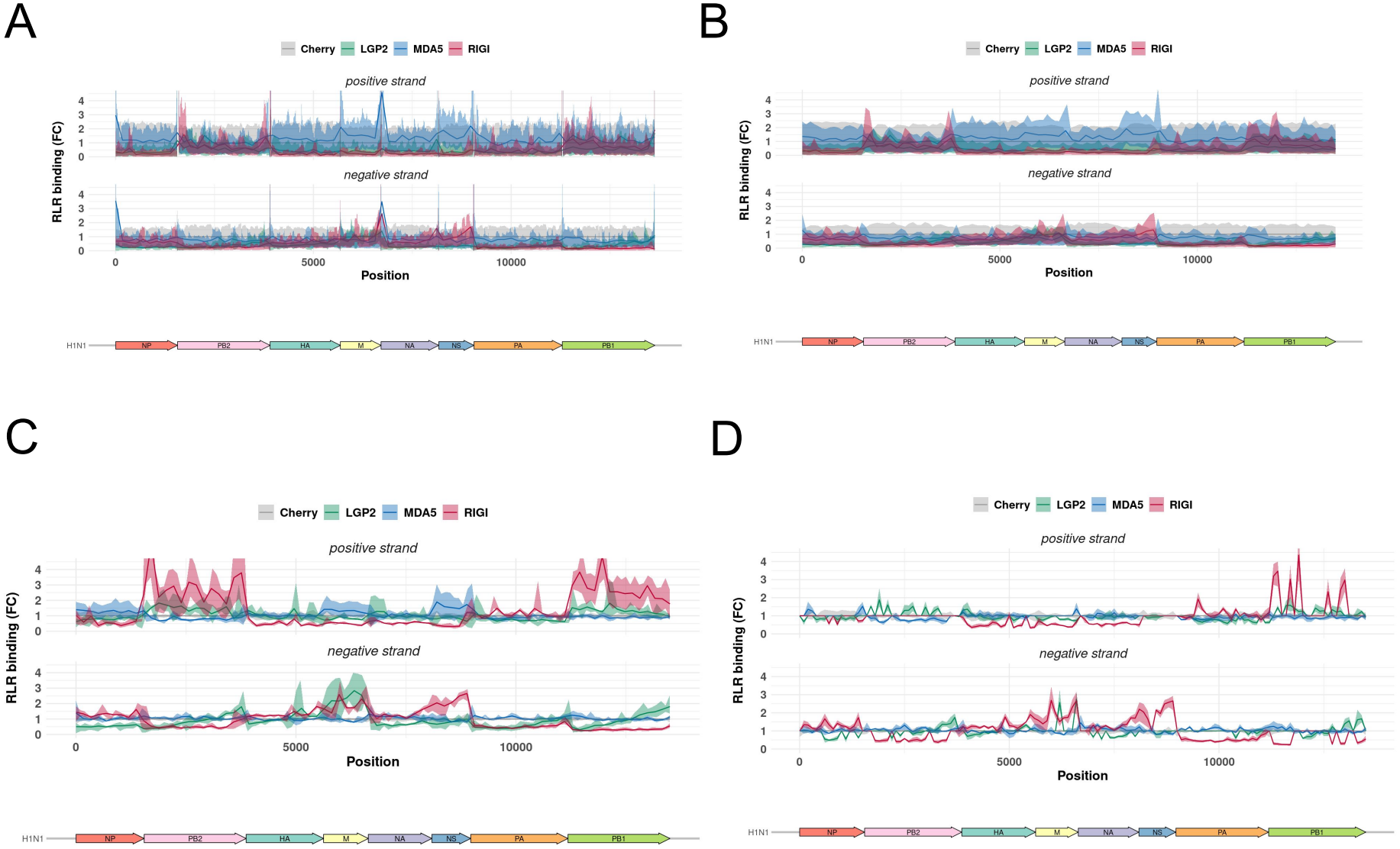
RLR binding profiles illustrating the effect of the three additional steps of the refined pipeline. **(A)** Initial RLR binding profiles using raw by-position coverage. **(B)** RLR binding profiles after implementing the sliding window approach (window size = 100 nt, step = 100 nt). **(C)** RLR binding profiles including TMM normalisation applied independently to each strand. **(D)** Final RLR binding profiles adding the coefficient of variation (CV) filtering of windows (30% threshold). For all panels **A-D**, the eight viral segments of IAV are concatenated and displayed with positive (top) and negative (bottom) strands. Viral segments are ordered as they are found in the genome fasta file: NP-PB2-HA-M-NA-NS-PA-PB1. Solid lines represent the mean RLR binding score across the three biological replicates per window; shaded areas indicate the min-max range. Lines are coloured by cell line LGP2, MDA5, RIG-I and mCherry that represents the non-specific binding control. An interaction between the RLR and the RNA is considered biologically relevant when the RLR binding score exceeds 2, as previously described in Chazal et al. (2018).

To explore the multidimensional structure of the data, we performed a principal component analysis (PCA) on the 500 most variable viral features across all samples (Supplementary Figure S1A). As expected, PC1 (85.1% of the total variability) explained the differences between total RNA and bead-enriched RNA samples. PC2 (7.86%) summarised the coverage variation among the same type of samples, and underlined the fact that total samples showed greater variability than bead samples and had higher sequencing depth (Supplementary Figure S1A), along which the total RIG-I samples already appeared slightly distinct from the other cell lines. PC3 (3.19%) segregated a particularly variable replicate for LGP2 (Supplementary Figure S1B). Finally, we observed that MDA5 bead samples had the lowest sequencing depth. This exploratory analysis revealed two major technical biases affecting RLR binding: library size differences and replicate variability. To address these systematic biases and improve signal reliability, we developed a comprehensive analytical pipeline that improves coverage quantification and incorporates statistical methods adapted from standard RNA-seq workflows for normalisation and replicate variability control (Figure 1B).

### Refining RLR binding score through normalisation

Our refined pipeline incorporates three sequential improvements (Figure 1B): (i) sliding window coverage calculation, (ii) TMM normalisation to correct for library size while maintaining its feature composition, and (iii) coefficient of variation filtering to account for replicate variability. Each step progressively enhances RLR binding score reliability, as illustrated in Figure 2B—D.

### Coverage threshold and sliding window calculation

We moved from by-position to by-window coverage calculation, transforming individual positions into feature-like sliding windows (window of size 100 nt, with a step of 100 nt). This quantification strategy smooths coverage variability at individual positions and enables the application of normalisation algorithms developed for bulk RNA-seq data analysis (Figure 2B). In samples with low infection rates, insufficient viral read proportions resulted in insufficient genome coverage, precluding robust RLR binding score calculation. We therefore applied a minimum viral genome wide coverage threshold of 50X for downstream analysis, a commonly used standard in genomics studies (Ajay et al., 2011).

### Coverage normalisation

To correct for library size and the effect of extreme coverage for specific features in RNP data, we adapted the TMM normalisation method (Robinson and Oshlack, 2010) from the edgeR package (Figure 2C). Normalisation factors were computed jointly on all samples, i.e. both bead and total samples, using the by-window coverage matrix. Because our main statistic is the bead-to-total coverage ratio, the two fractions must be placed on a common scale, which requires a single normalisation run rather than separate runs per fraction. We used the total sample from the control condition (Total_mCherry, replicate 1), which is the least affected as it is not subject to the pulldown or the overexpression of RLR, and therefore best supports the TMM hypothesis that most windows are not differential.

Supplementary Figure S2A illustrates the impact of normalisation on coverage distribution across samples. Boxplots represent the distribution of coverage values for: all genomic positions (left panel), 100 nt windows before (middle panel) and after TMM normalisation (right panel). Without normalisation (left and middle panels), coverage distributions varied substantially between samples, with considerable differences in median values. This variability was present both at the position level (left panel) and after sliding window aggregation (middle panel), indicating that technical biases related to library size persisted regardless of the quantification approach. While the sliding window approach reduced within-sample noise by smoothing position-to-position fluctuations, it did not address the systematic differences in read coverage between samples. In contrast, following TMM normalisation (right panel), coverage distributions became consistent across all samples, with aligned median values and more comparable interquartile ranges in particular for the negative strand genome. Normalisation thus removes the library size-dependent differences after window aggregation, placing all samples on a comparable scale; residual differences in coverage can then be interpreted as sample-specific rather than depth-driven.

### Strand-specific normalisation

Across viral genomes, we observed that the negative-strand was typically covered at higher depth than the positive one (Supplementary Figure S2A). As a result of this pronounced strand asymmetry, higher-coverage strand would dominate the calculation of the normalisation factor when applying TMM normalisation jointly across both strands (Supplementary Figure S2B). Although TMM nominally accounts for differences in the overall coverage profile of the sample, the scaling factor is in practice derived only from windows passing the M- and A-value trimming thresholds that, for negative/positive-sense viruses, are more frequent on the higher-coverage strand. We therefore applied TMM normalisation independently to each strand (Supplementary Figure S2C), allowing the positive-strand coverage distribution to be scaled according to its own composition rather than being biased by the higher-coverage of the negative strand. Each strand is thus treated as a separate quantification space with its own coverage composition.

Although our RLR binding score is a 4-term ratio, it may be interesting to represent the data in a two-factor ratio in order to directly see the impact of the bead-to-total ratio. We compared bead-to-total coverage ratios for IAV using joint and per-strand normalisation (Supplementary Figure S2D—E). Joint normalisation led to ratio values for the positive strand that are two orders of magnitude bigger than those of the negative strand. This disequilibrium is corrected by the per-strand normalisation, while keeping the peculiarities of each strand profile, with positive- and negative-sense peaks that do not necessarily co-localise along the genome. This confirms that the two strands generally carry independent biological information.

This strand-wise procedure does not, in itself, improve the statistical accuracy of the normalisation for either strand individually. However, it prevents local variations on both strands from being systematically masked by the dominant strand, thereby providing a more balanced representation of RLR binding across the viral genome (Supplementary Figure S2B-C). This is the case for RIG-I- and LGP2-specific ligands, whose profiles are better captured by per-strand normalisation, which also provides a better correlation with experimentally validated immunostimulatory activity (Üresin et al., 2026).

### Inter replicate variability filtering

Finally, we implemented a coefficient of variation (CV) filtering strategy, to remove windows displaying excessive variability between biological replicates and address the remaining source of variability affecting RLR binding detection accuracy. This step relies on the fact that, in the refined method, the binding score is computed replicate-wise: the bead-to-total ratio is formed within each biological replicate, and the RLR and control ratios are combined replicate by replicate, rather than being averaged beforehand as in (Üresin et al., 2026). Three independent binding estimates are therefore available for each window, and their dispersion provides a direct measure of reproducibility. The CV was calculated as the ratio of the standard deviation to the mean coverage across the three biological replicates for each window. Windows exhibiting a CV exceeding a pre-defined threshold were considered unreliable and their RLR binding was set to background level, i.e. 1.

We systematically evaluated CV thresholds of 20%, 30%, 40% and 50% to determine the optimal filtering stringency. Supplementary Figure S2F displays heatmaps showing the proportion of windows exceeding each CV threshold for each segment, RLR, and strand. A higher number of windows liable to be filtered was observed for positive-sense reads than for the negative-sense most likely linked to the ∼10 times lower sequencing depth registered for the positive strand (Supplementary Figure S2A, right panel). A 20% threshold appeared too stringent, filtering out between 62 and 100% of the windows across all segments on the negative strand for LGP2 and a substantial proportion of windows for two other RLRs. Conversely, a 50% threshold retained excessive noise, particularly on the negative strand for LGP2. The 30% threshold provided an optimal balance on this dataset, effectively filtering high-variability windows on the positive strand while preserving biologically relevant signals on the negative strand. However, the optimal CV threshold is dataset-dependent: experiments with lower biological reproducibility or shallower sequencing depth may require more relaxed thresholds (40% or higher), while datasets with good consistency may tolerate more stringent filtering (20%). We therefore recommend empirically testing multiple CV thresholds based on replicate quality, known positive controls and functional validations when available.

Following this refined analysis, RLR binding profiles confirmed RIG-I interactions with the M and NS vRNA, and 5’/3’ regions of PA, as well as an enrichment between LGP2 and 5’ vRNA of M segment, while the non-specific interactions initially observed between MDA5 and cRNA segments disappeared (Figure 2D) (Baum et al., 2010; Üresin et al., 2026). Moreover, with the refined protocol of data analysis RIG-I-specific binding to PB1 segment regions was observed (Figure 2D). Thus, CV filtering successfully identified and removed regions of high variability while predicting novel and further validating previously described bindings with viral sequences (Baum et al., 2010; Üresin et al., 2026), demonstrating the effectiveness of this methodological improvement.

### Validation of the normalisation approach through controlled library size simulation

To evaluate the robustness of the normalisation method, two experiments were conducted using the IAV dataset.

#### Systematic evaluation of predefined coverage imbalance scenarios

In order to assess the impact of strong differences in library size on the results obtained using our normalisation method, we tested all possible forms of imbalance forcing one to three orders of magnitude variations among the four different libraries used for the RLR calculation (i.e. total RNA and bead RNA for RIG-I and mCherry samples).

The experiment was designed using controlled conditions by specifying the exact number of reads per library and using a single biological replicate. Four simulated and controlled datasets were created by randomly subsampling 3K, 30K, 300K and 3M reads per sample, corresponding to the viral genome coverages from ~15X to ~15,000X. The 3M reads upper boundary was determined by the library with the lowest sequencing depth in our IAV dataset.

Eight different scenarios were systematically designed to test various combinations of low vs high coverage samples (Figure 3A—C). Case 0 served as the control scenario where all samples exhibited identical read numbers, providing the reference binding profile. Cases 1-4 represented single-sample dominance scenarios with only one high coverage sample, and all other samples containing 10, 100 or 1000-fold fewer reads. Cases 5-7 represented mixed dominance scenarios where two samples were selected from the highest coverage dataset and two from the low coverage dataset, creating intermediate imbalance conditions. For each scenario, RLR binding was calculated both without (Figure 3B) and with (Figure 3C) our normalisation pipeline to directly demonstrate the impact and effectiveness of our methodological improvements. To verify the consistency of our results, the experiment was performed on additional biological replicates of RIG-I and mCherry of the IAV dataset (Supplementary Figure S3A—D). We initially tested these scenarios using the 300K and 3M datasets (Figure 3A—C). The results of the simulation study revealed a significant effect of library size imbalances on the accuracy of the binding profile. As expected, the control case (red line, case 0) maintained consistent RLR binding profiles regardless of normalisation status (Figure 3B—C). Without normalisation, single-sample dominance scenarios (cases 1-4) produced systematic artefacts that diverged from the validated profile and could lead to erroneous biological conclusions (Figure 3B). Specifically, cases 3 and 4 exhibited complete signal loss genome wide with RLR binding coverage close to 1. Conversely, cases 1 and 2 showed dramatic signal inflation, with RLR binding scores above 10 even for non-bound segments such as NP and NS on the positive strand. This phenomenon is caused directly by library size effects in the RLR binding calculation denominator, where samples with disproportionately high or low coverage skew the binding ratios. Mixed dominance scenarios (cases 5-7) produced even more substantial signal distortions. Notably, case 5, where RIG-I bead and mCherry total samples both have maximal coverage, represents the worst scenario, exhibiting the most dramatic artificial signal inflation in comparison to the control case 0 (Figure 3B). In this configuration, the RLR binding formula is maximally distorted: the numerator (RIG-I bead / RIG-I total) is inflated due to high bead coverage, while the denominator (mCherry bead / mCherry total) is simultaneously reduced due to high mCherry total coverage. This dual effect amplifies the binding signal to extremely high values (>30-fold) even for genomic regions with no genuine RLR interaction. This case illustrates how specific combinations of library size imbalances can synergistically amplify technical biases. In contrast, cases 6 and 7 produced substantially underestimated binding profiles. Following normalisation, all scenarios yielded an RLR binding profile comparable to the control case 0, demonstrating that the approach eliminates calculation artefacts driven by any kind of library size imbalance (Figure 3C). Finally, we evaluated whether lower sequencing depths lead to reliable RLR binding detection by repeating the experiment using the 3K and 30K datasets instead of 300K (Supplementary Figure S3E—F). The 3K dataset exhibited severe signal instability on both positive and negative strands, producing unreliable binding estimates across the entire genome. The 30K dataset showed improved performance on the negative strand but retained substantial artefacts on the positive strand that are typically connected to low coverage. These results demonstrate that, even with normalisation, a minimum coverage threshold is essential for a robust RLR binding quantification. Indeed, both the 3K and 30K datasets failed to meet the 50X threshold required for reliable analysis, confirming the relevance of our initial filtering criterion.

**Figure 3.**
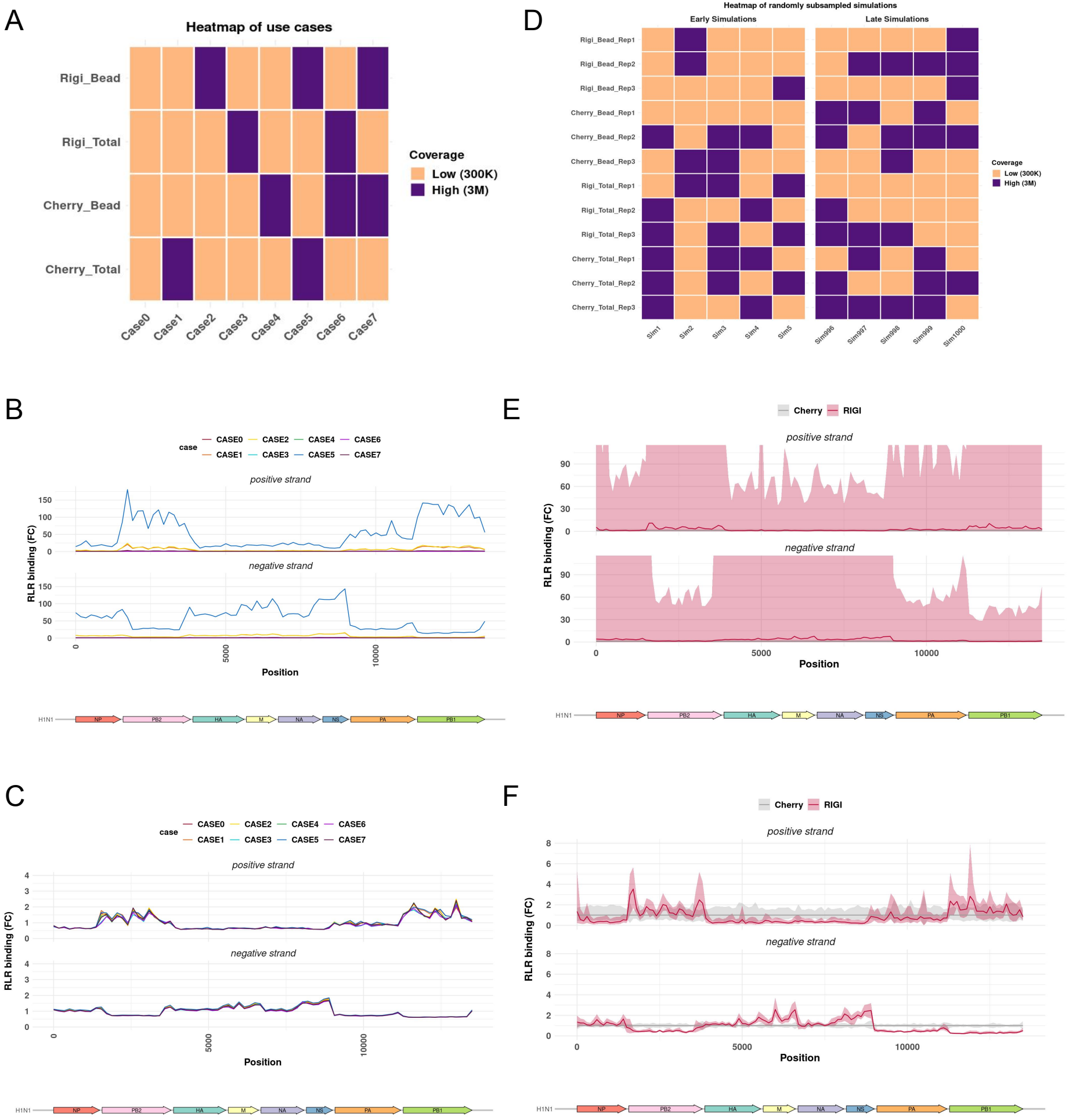
Validation of normalisation robustness under sequencing depth imbalances. *Predefined coverage imbalance scenarios (A-C).* **(A)** Illustration of library size distribution for the eight predefined imbalance scenarios (Cases 0-7). Rows represent the four samples used for RLR binding calculation (RIG-I bead, RIG-I total, mCherry bead, mCherry total); columns represent individual cases. Colour scale indicates library size: purple = low depth (300K reads), orange = high depth (3M reads). Case 0 represents the control, where the four samples have identical library size (300K reads); Cases 1-4 represent single-sample dominance scenarios, with one sample replaced by the high library size (3M reads) counterpart; Cases 5-7 represent mixed dominance scenarios, with two samples replaced by their 3M reads counterparts. **(B, C)** RLR binding profiles for RIG-I across the eight imbalance scenarios, calculated with the initial **(B)** and the refined method **(C)**, using a sliding window of 100 nt and a step size of 100 nt. *Coverage imbalance among biological replicates (D-F).* **(D)** Illustration of library size distribution for a representative subset of the Monte Carlo simulations. For each simulation the 12 samples (RIG-I and mCherry, total and bead for the three biological replicates) were randomly assigned a high (3M) or low (300K) library size, with imbalance proportions across samples ranging from 20% to 80%. Colour scale as in **(A)**. **(E, F)** RLR binding profiles across the 1000 Monte Carlo simulations, calculated with the initial **(E)** and the refined method **(F)**, using a sliding window of 100 nt and a step size of 100 nt. Lines show the mean profile across the 1000 simulations per window; shaded areas show the min-max range.

### Evaluation of random coverage imbalance among biological replicates

We then studied the effect of strong differences in library size among the 4 libraries, including replicate variation. Rather than fixing specific cases, a Monte Carlo simulation approach was employed where each of the 12 samples (RIG-I and mCherry, both Total and Bead for the three biological replicates) was randomly assigned to either high (3M reads) or low (300,000 reads) coverage for each simulation, with this process being repeated 1000 times (Figure 3D). In our simulation we explored imbalance proportions ranging between 20% to 80% of the twelve samples used per iteration. This design generates all possible combinations of coverage scenarios, providing comprehensive assessment of normalisation robustness under realistic technical variability.

For each simulation, RLR binding was calculated without (Figure 3E) and with (Figure 3F) our normalisation pipeline. While the mean simulation (red line) showed a profile similar to the initial control case 0, the variability between simulations (shaded area) displayed dramatic fluctuations without normalisation, with binding scores varying over a 100-fold range. This demonstrates the impact of extreme inter-replicate variability on the initial method (Figure 3E). In contrast, the normalised signal provided consistent and accurate binding profiles (Figure 3F).

These results confirm that our normalisation approach effectively handles strong library size variations for the prediction of RLR binding. However, systematic parameter optimisation is challenging due to the still limited availability of ground truth data for viral RNA-RLR interactions, requiring empirical validation approaches. Having established the robustness of our normalisation approach through controlled simulations, we next evaluated its performance on previously published viral datasets to assess broader applicability.

### Real-world application to diverse viral datasets demonstrates broad applicability

We applied our refined method of RLR-specific RNA binding analysis to viruses whose RLR binding profiles have already been characterised in previous studies. We selected the rabies virus (RABV) vaccine strain (SAD) dataset from Aouadi et al. (2024), and Mopeia virus (MOPV) ExoN-deficient mutant dataset from Noy et al. (2026). RABV has a non-segmented, negative-sense, single-stranded RNA genome of approximately 12kb. MOPV possesses a bi-segmented, negative-sense, single-stranded RNA of 10.5kb, with an ambisense coding strategy. Samples from the RABV dataset were sequenced between 25 and 65M reads, with a percentage of viral reads around 0.3% and a coverage between 180X and 1,200X. Samples from the MOPV dataset have a sequencing depth between 20 and 43M reads, with a percentage of viral reads around 0.7%, providing a coverage between 100 and 1,000X. The coverage for these two viruses is therefore above the 50X lower threshold and appropriate for a reliable RLR binding score calculation. Aouadi et al. showed that RIG-I is the main actor in recognising rabies virus (RABV) RNA. Our initial method detected RIG-I enrichment at the 5’ end of the negative strand and the 3’ end of the positive strand despite the two orders of magnitude variation in library size among samples (Figure 4A). The same analysis, however, also reported MDA5 enrichment across the full-length viral genome. This pattern was not supported by functional data: RNAs immunoprecipitated with MDA5 did not induce type-I IFN above background in a reporter assay, whereas RIG-I-bound RNAs did (Aouadi et al. 2024). Interestingly, when applying our refined method (Figure 1B), we confirmed the RIG-I binding pattern while completely discarding the MDA5-binding signal (Figure 4B). Noy et al. demonstrated that RIG-I preferentially binds the 5’ termini and the intergenic regions of both segments. Unlike RABV, the MOPV dataset illustrates a complementary challenge: by applying our initial method to this dataset (Figure 1A), we were unable to detect these interactions. The substantially higher sequencing depth of the mCherry control samples compared to RIG-I samples led to an overestimation of mCherry binding, which masked the specific RIG-I signal (Figure 4C). By contrast, our refined method corrects for this library size disparity, bringing mCherry and RIG-I coverage profiles to a comparable scale. This normalisation step revealed the expected RIG-I binding at the 5’ termini and intergenic regions of both the S (including NP and GPC genes) and L (including L and Z genes) segments, consistent with the interactions previously reported by Noy et al. (Figure 4D). Together, these two published datasets provide an opportunity to test the performance of our new normalisation approach in two contrasting scenarios. In the RABV, an enrichment without functional evidence was discarded without losing the validated signal; in the MOPV, functionally validated interactions masked by an unfavourable depth imbalance were properly recovered.

**Figure 4.**
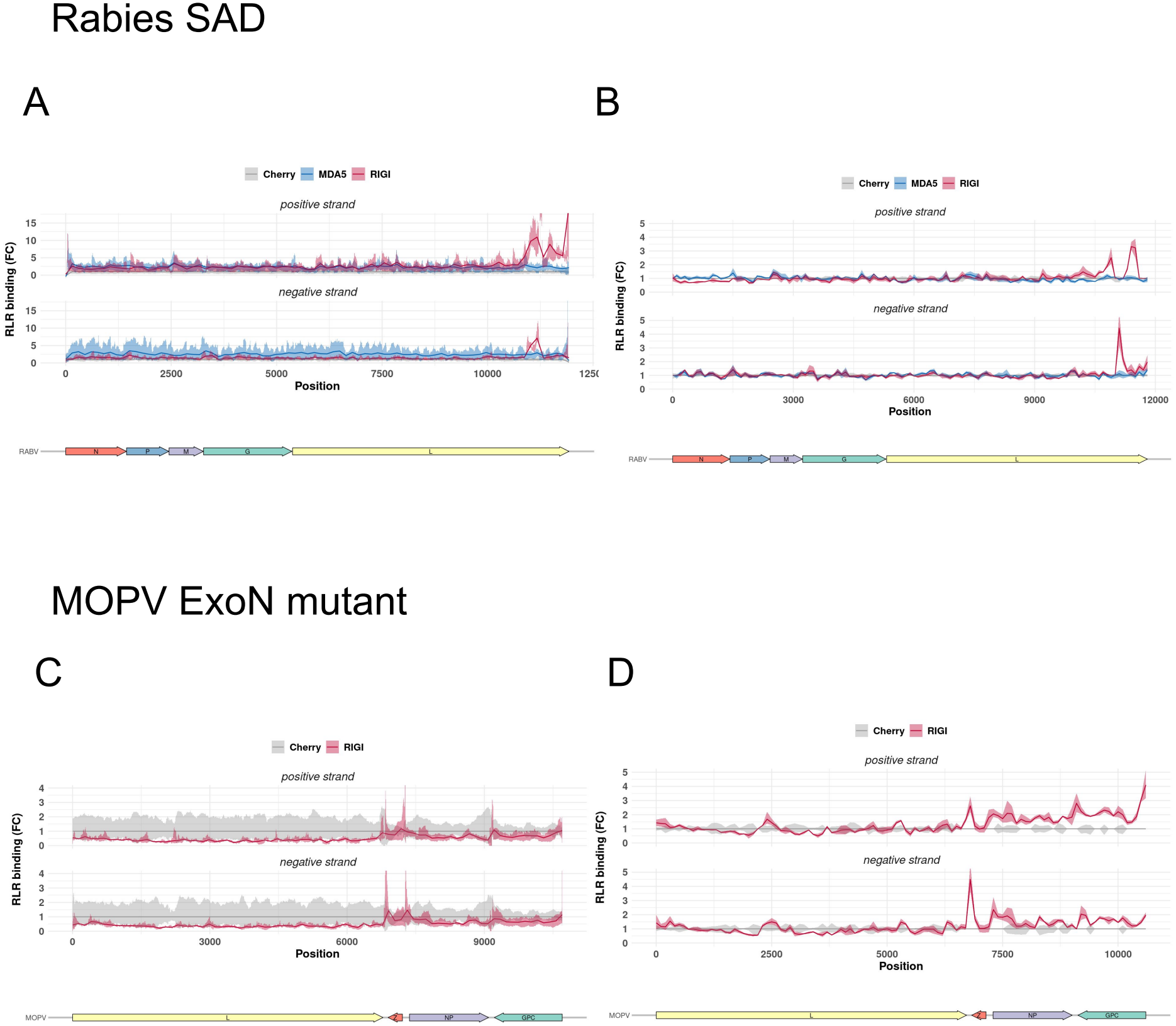
Application of the refined method to previously published datasets. (A, **B)** RLR binding profiles for the rabies virus (RABV) vaccine strain (SAD) Aouadi et al. (2024), calculated using the initial **(A)** or refined **(B)** method. **(C, D)** RLR binding profiles for the Mopeia virus (MOPV) ExoN-deficient mutant Noy et al. (2026), calculated using the initial **(C)** or refined **(D)** method. Lines are coloured by cell line RIG-I, MDA5 and mCherry that represent the non-specific binding control.

### Methodological considerations for different datasets

The effectiveness of our approach depends on several methodological choices that must be tailored to handle the diversity of viral genome architectures and RLR binding profiles. Key considerations include optimising the size and step of the sliding window for signal resolution and managing segmented genomes.

The optimal sliding window size must strike a balance between signal resolution and noise reduction. It should be large enough to capture meaningful and non sparse biological signals, without masking local or specific variations of interest. Using our IAV RIG-I dataset, we tested different window sizes ranging from 50 to 200 nt, while varying the step size between 50% and 100% of the window size (Supplementary Figure S4). Windows of 50 nt, regardless of step size, introduced the most local variation of the binding score and exacerbated the inter replicate variability (Supplementary Figure S4A). Conversely, windows of 200 nt over-smoothed the signal, leading to a partial loss of the enrichment peaks on the NS and M segments, regions known to interact with RIG-I (Supplementary Figure S4C). Windows of 100 nt provided the best compromise (Supplementary Figure S4B), preserving biologically relevant local variations while sufficiently reducing noise.

Furthermore, the choice of window size directly impacts the total number of features generated, which has implications for normalisation stability. TMM normalisation relies on a large number of features to produce stable scaling factor estimates. With too few features, the trimming procedure becomes less effective and scaling factors more variable. Compared to 200 nt windows, 100 nt windows generate twice as many features, thereby enhancing the statistical robustness of TMM normalisation.

Therefore, the optimal window size is inherently dependent on genome size. With a total genome size of 13.5 kb, IAV yields only 135 windows of 100 nt per strand, which represents a lower bound for stable TMM scaling factor estimation and is precisely why 100 nt was preferred over larger windows: doubling the window size would halve the number of features, further destabilising the trimming procedure. However, this parameter should be adjusted accordingly for other viral systems whose genomes can vary between 1.7 kb (Human Hepatitis D Virus) and 31 kb (Mouse Hepatitis Virus). For segmented genomes, such as IAV, optimising the number of features (windows) implies also aligning the segments end-to-end to obtain a continuous genome. During this in silico genome preparation, we recommend inserting stretches of N nucleotides (of at least the read length) between segments to prevent reads being mapped artificially across segment boundaries. We also observed that small step sizes resulted in increased signal variability independently of the window size (Supplementary Figure S4). This is not surprising, as small step sizes create artificially duplicated signals due to overlapping windows. Consequently, what would be a single outlier position (appearing once) is quantified more than once. Step size equal to the window ensures non-overlapping, independent windows. Based on all the above observations, the genome size and architecture of IAV, and the binding profile of RIG-I, we slightly modified our previous data analysis (Üresin et al., 2026) and considered a window size of 100 nt with a non-overlapping step size of 100 nt the best option for the RLR binding quantification in this dataset, instead of a window size of 100 nt with a 50% overlap (step size of 50 nt).

## Discussion

Upon reviewing the methodological approaches employed in our prior RNP studies (Sanchez David et al., 2016; Chazal et al., 2018; Vabret et al., 2022; Aouadi et al., 2024), we identified several unaddressed biases, such as the impact of library size and biological replicate consistency. These limitations prompted the development of a refined analytical method incorporating a normalisation step to account for differences in library size and a CV-based filtering procedure. The final method leads to robust detection of biologically relevant RLR binding for settings with a 10-fold difference in library size among replicates of bead or total RNA samples. We postulate that this new normalisation approach is applicable to RNA viruses with variable genome structure (segmented or not) and polarities. TMM estimates scaling factors by comparing log-fold changes in counts between samples, first selecting the features with the lowest variability across samples before trimming the most extreme values to minimise the influence of outliers. Although TMM produces results comparable to the DESeq2 size factor method for normalising RNA-seq data (Dillies et al., 2013), we favoured TMM for its robustness to outliers, a property particularly advantageous given the highly variable coverage patterns observed across viral genomes (Chen et al., 2025). Applying TMM normalisation to sliding window data raises important theoretical considerations. Unlike standard RNA-seq applications, where TMM operates on (presumed) independent biological features (genes), our sliding windows represent artificially defined genomic segments that are inherently interdependent. Furthermore, TMM assumes that most features are not differentially expressed between conditions. However, when comparing bead RNA and total RNA samples, substantial enrichment is expected by design. As a consequence RLRs that would bind over an important proportion of the viral genomes would have their binding profile penalised after normalisation. This situation may require the addition of synthetic RNA to perform a spike-in normalisation (Jiang et al., 2011; Paul et al., 2016), for which there is no experimental protocol yet in RNP approaches. Additional counts distribution assumptions warrant consideration. Upon exploring the data, we observed strong differences in coverage between the negative and positive strands due to viral RNA genome polarity. Unlike basic normalisation approaches such as Reads Per Kilobase of transcript per Million mapped reads (RPKM), Transcripts Per Million (TPM) or Counts Per Million (CPM), which only consider sequencing depth and/or gene length, TMM normalisation adjusts the scaling factors by considering library composition (i.e. differences due to biology, such as different samples containing different active genes). However the TMM normalisation failed to account for the differences in coverage due to genome polarity. This led us to prefer the per-strand normalisation that allows a better performance of the TMM normalisation and avoids potential biases in the calculation of the normalisation factor produced by the higher-covered strand. This approach nonetheless carries a limitation. Because each strand is scaled according to its own composition, the ratio between positive- and negative-strand abundance is no longer preserved across samples. A sample with more active viral replication may therefore show a genuine biological increase in positive-strand abundance relative to the negative strand. Joint normalisation preserves this between-strand ratio across samples, whereas separate normalisation erases it by forcing each strand to a comparable total.

The filtering with the CV is perhaps the most empirical aspect of our method, accounting for inter-replicates variability that cannot be easily explained in the RLR binding studies. A general rule of thumb for the threshold is that it should capture the upper limit of variability along most of the viral genome, while preserving signal in regions of known biological relevance. Since part of this variability could reflect several biological phenomena, such as dynamic or transient RLR-RNA interactions that vary during infection or differential binding efficacies among RLR molecules, the CV filtering needs to be applied with caution.

Beyond the RLR family, this methodological approach could be adapted to investigate other cytoplasmic RNA sensors and RNA-binding proteins, such as protein kinase R (PKR) (Ahmad et al., 2025), that interact with structured or double-stranded RNA across pathogen genomes. Moreover, RNA—protein interactions are evolutionarily conserved and implicated in a wide range of essential biological processes across all domains of life, including bacteria, archaea, and eukaryotes, where they regulate gene expression, RNA processing, stability, translation, intracellular transport, and RNP complex assembly (Pagliuso et al., 2019). We propose that our RNA-specific ligands normalisation pipeline can be extended to characterise RNA signatures in different types of RNP complexes.

## Materials and Methods

### Data

The primary dataset consists of influenza A virus (IAV) H1N1 infection of HEK293 cell lines expressing tagged RIG-I, MDA5, LGP2, or mCherry control, as described in Üresin et al. (2026). This dataset comprises 24 samples including 3 independent biological replicates for RIG-I, MDA5, LGP2 and mCherry, after and before affinity chromatography. Additional validation was performed using previously published datasets: Mopeia virus (MOPV) data from Noy et al. (2026), available in the European Nucleotide Archive under accession number PRJEB101864. Rabies virus (RABV) data from Aouadi et al. (2024) is accessible through Gene Expression Omnibus database through accession number GSE196051. These datasets were selected to evaluate method performance across different viral systems and library characteristics.

### Data preprocessing

Sequencing reads were generated using Illumina stranded single-end sequencing with a read length of 65 nt. Reads were preprocessed to remove adapter sequences and low-quality reads using Cutadapt version 2.10 (Martin, 2011). Only reads with a minimum length of 25 nucleotides were retained. These reads were aligned onto the IAV genome (Influenza A virus (Guangdong-Maonan/SWL1536/2019|EPI_ISL_37708) H1N1 from NCBI) using Bowtie2 version 2.3.5.1 configured to very sensitive mode (Langmead and Salzberg, 2012). Coverage analysis by strand was performed using BEDTools version 2.29.2 with the command “genomecov -d” (Quinlan and Hall, 2010). The complete preprocessing workflow is implemented in the Snakemake-based RNAsig pipeline (https://gitlab.pasteur.fr/rlegendr/rnasig/) (Köster and Rahmann, 2012).

### Quality control procedures

mCherry and RLRs expression levels were quantified across all samples using read counts. Data were transformed using the variance stabilising transformation (VST, DESeq2 version 1.48.1) (Love et al., 2014) before exploratory data analyses. Principal component analysis (PCA) was performed using the Stats package (version 4.5.1) in R to validate data structure and identify potential technical unwanted effects. Strand distribution was calculated as the ratio of positive strand reads to total viral reads, with samples showing >80% bias towards either strand flagged for review.

### Sliding window implementation

By-position coverage matrices were transformed using a sliding window approach implemented with the zoo R package (version 1.8-14) (Zeileis and Grothendieck, 2005). A non-overlapping window size of 100 nt (step size = 100 nt) was applied to the concatenated viral genome. For each window, read counts were summed across constituent positions.

### TMM normalisation

Normalisation was performed using the Trimmed Mean of M-values (TMM) method from the edgeR package (version 4.6.3) (Robinson and Oshlack, 2010). To account for the strand-specific coverage asymmetry, TMM normalisation was applied independently to the positive- and negative-strand count matrices. Normalisation factors were computed jointly on all samples, i.e. both bead and total samples, using the by-window coverage matrix. The reference sample was fixed to the total sample of the control condition (Total_mCherry, replicate 1) rather than selected automatically. For each strand, normalisation factors were calculated using the calcNormFactors function with default parameters, and scaling factors were computed as f= tmm * N / mean(tmm * N), with tmm representing TMM factors and N representing library sizes of each sample. Raw counts for each strand were then scaled by their corresponding scaling factors to obtain normalised coverage values, and the two strands were subsequently recombined for downstream analysis.

### Coefficient of variation filtering

For each window, the bead-to-total coverage ratio was computed independently in each of the three biological replicates, and the CV was calculated as the ratio of the standard deviation to the mean of these three values. Windows exhibiting a CV above a pre-defined threshold were considered unreliable and their RLR binding score was set to 1.

### RLR binding calculation

RLR binding was calculated as previously described (Chazal et al., 2018), with the modification that normalised coverage values were used. Briefly, binding enrichment was computed as the ratio of bead sample coverage to total sample coverage, further normalised against mCherry control samples.

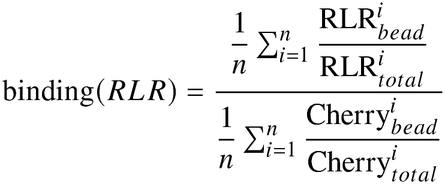

where *n* is the number of independent biological replicates, and *RLR^i^_bead_* and *RLR^i^_total_* denote the coverage obtained from the bead and total fractions of the same biological replicate *i*. The pairing is therefore preserved at the level of the ratio: a bead sample is never compared to the total RNA of another replicate.

### Simulation study

Reads aligned against the viral genome were extracted with samtools (version 1.21) and transformed into Fastq. Seqtk sample (version 1.4) was used to randomly select 3K, 30K, 300K, and 3M of reads with a seed of 100. The RNAsig pipeline (https://gitlab.pasteur.fr/rlegendr/rnasig/) is used to align reads against IAV genome (Influenza A virus (Guangdong-Maonan/SWL1536/2019|EPI_ISL_37708) H1N1 from NCBI) with bowtie2 (version 2.3.5.1) and genome coverage is calculated using BEDtools genomecov (version 2.29.2). Cases were created using genome coverage files from different depths, according to the scenario. RLR binding was calculated for each simulated dataset using the same sliding window, TMM normalisation, and CV filtering pipeline described above (window size = 100 nt, step size = 100 nt).

To assess the robustness of RLR binding quantification when sequencing depth varies between samples, we employed a two-stage simulation strategy.

First, we constructed datasets comparing each baseline depth (3K, 30K, or 300K) against the maximal depth (3M) to systematically evaluate specific imbalance scenarios. For each comparison (e.g., 300K vs 3M), we generated eight predefined scenarios based on which samples were modified:

- Case 0 (control case): all four samples (RIG-I bead, RIG-I total, mCherry bead, mCherry total) kept at the baseline depth
- Cases 1-4: one sample replaced by its 3M-depth counterpart while the other three remained at baseline
- Cases 5-7: two samples replaced by their 3M-depth counterparts while the other two remained at baseline

However, given the mathematical structure of our RLR binding formula, certain combinations of modifications yield mathematically equivalent results. For instance, increasing depth in both the bead and total fractions of the same condition (e.g., RIG-I bead and RIG-I total) results in proportional scaling of both numerator and denominator, effectively cancelling out the depth imbalance. Similarly, modifying three samples is algebraically equivalent to modifying only the fourth sample in the opposite direction. Therefore, several scenarios collapse into equivalent cases when computing RLR binding values. To extend beyond these predefined scenarios and comprehensively evaluate normalisation robustness under realistic technical variability, we implemented a Monte Carlo simulation approach. Rather than fixing specific cases, each of the 12 samples (RIG-I and mCherry, both Total and Bead for 3 biological replicates) was randomly assigned to either high (3M reads) or low (300K reads) coverage for each simulation iteration. We explored imbalance proportions ranging randomly from 20% to 80% of the twelve samples, with the entire process repeated 1,000 times.

All genome coverage files and complete analysis code are available as R Markdown notebooks on our GitLab repository (https://gitlab.pasteur.fr/rlegendr/rlr_refined_method).

## Statistical analysis and visualisation

All analyses were performed in R (version 4.5.1). Boxplots and coverage plots were generated using ggplot2 (version 3.5.2), tidyr (version 1.3.1), and rtracklayer (version 1.68.0) for adding annotation.

## Availability of data and materials

The data discussed in this publication have been deposited in NCBI’s Gene Expression Omnibus (GEO; https://www.ncbi.nlm.nih.gov/geo/) under accession numbers GSE287560 and GSE196051, and in the European Nucleotide Archive (ENA; https://www.ebi.ac.uk/ena) under accession number PRJEB101864. The pipeline is available here: https://gitlab.pasteur.fr/rlegendr/rnasig/ The code used to generate the figures presented in this manuscript can be accessed via the following link: https://gitlab.pasteur.fr/rlegendr/rlr_refined_method

## Acknowledgments

RL would like to thank Dr Vincent Guillemot for insightful discussions and suggestions. We acknowledge the valuable discussions and feedback received from participants during the poster session at the JOBIM25 conference. We would like to thank members of the Interactomics, RNA and Immunity laboratory and the Bioinformatics and Biostatistics Hub for their support. We are grateful to Biomics Platform, C2RT, Institut Pasteur, Paris, France, supported by France Génomique (ANR-10-INBS-09) and IBISA for RNA sample sequencing. This work was supported by Programme de Recherche Transversal from the Institut Pasteur (PTR2022-483 RModsignaling, AVK), 4th year PhD fellowship ANRS00982-R-AR1 for DU and a fellowship for international mobility of PhD students (Université Paris Cité) for DU. This work used the computational and storage services (MAESTRO cluster) provided by the IT department at the Institut Pasteur, Paris.

## Author contributions

R.L., C.C., and A.V.K. conceived the study. R.L. developed the refined method, performed all computational analyses, and wrote the original manuscript. H.V. provided statistical expertise. D.U. contributed to experimental validation. C.C. and A.V.K. provided supervision and methodology guidance. All authors participated in the investigation, contributed to manuscript revision, and approved the final version.

## Supplementary Figure legends

**Supplementary Figure 1.**
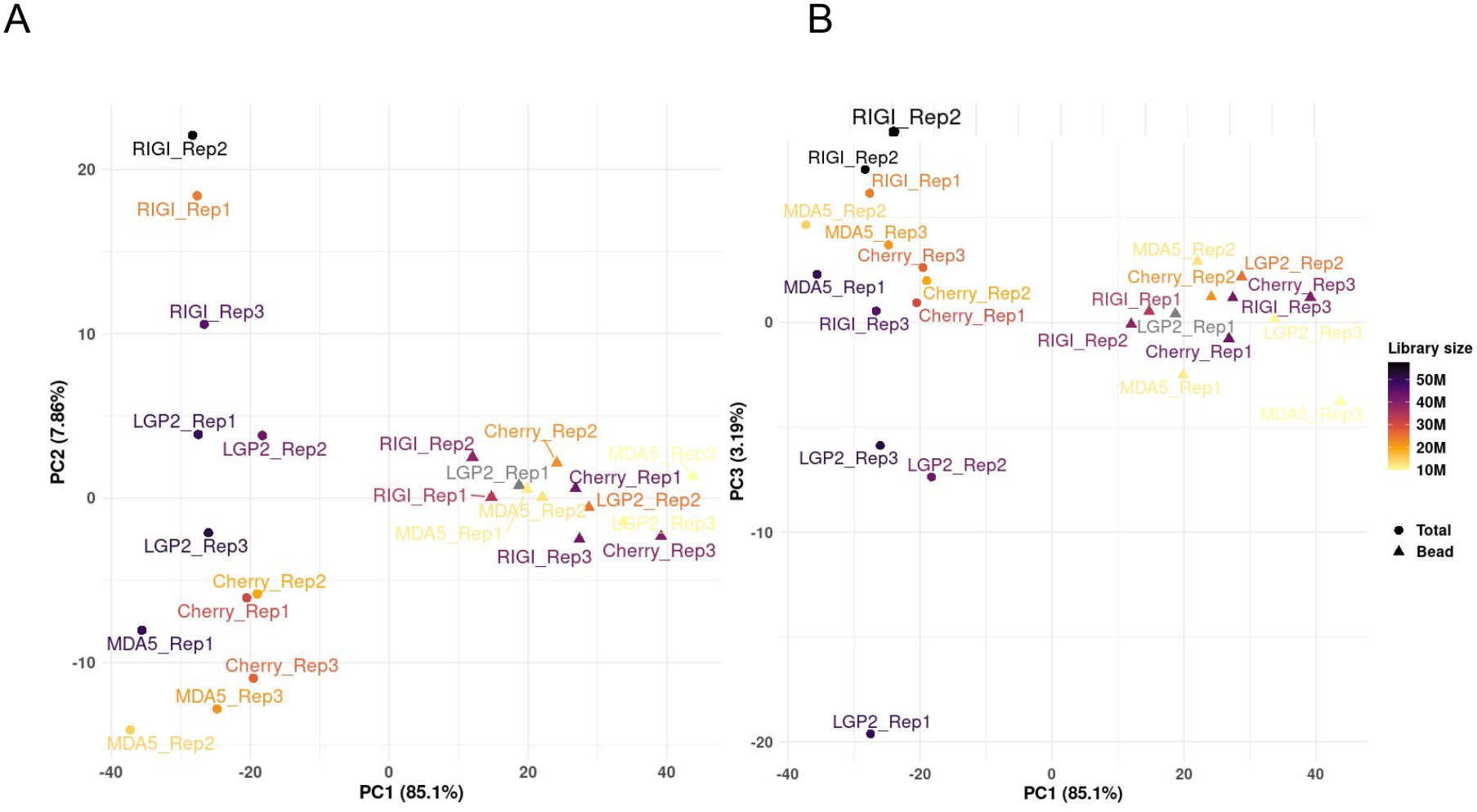
Principal component analysis of viral genome coverage across RLRs. **(A)** Principal component analysis (PCA) of variance-stabilising transformed (VST) by-window coverage, projected on PC1 and PC2. **(B)** PCA projection on PC1 and PC3. In both figures circles represent total RNA samples, triangles represent bead RNA samples, and points are coloured by library size defined as the total number of reads mapped to the viral genome.

**Supplementary Figure 2.**
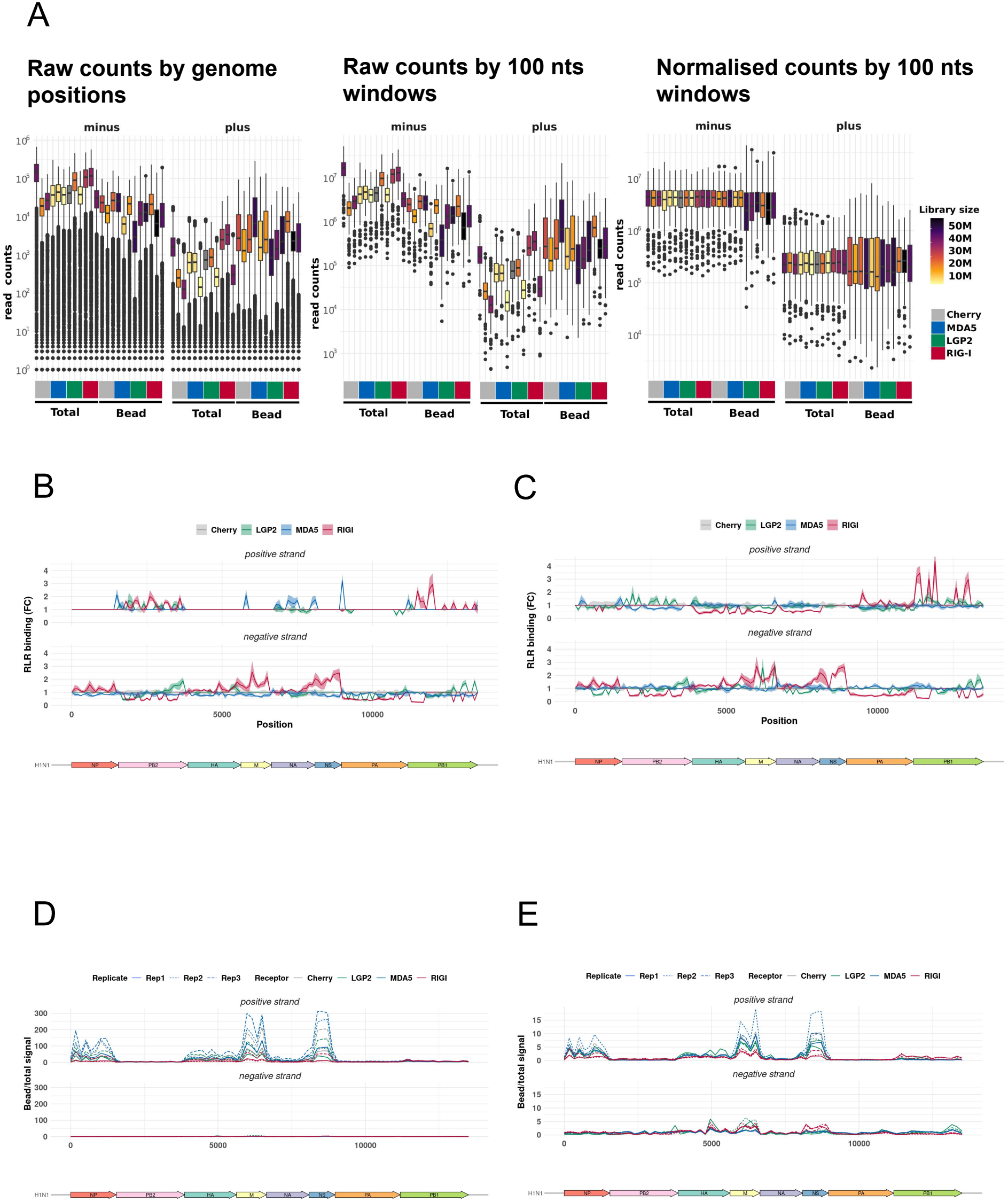
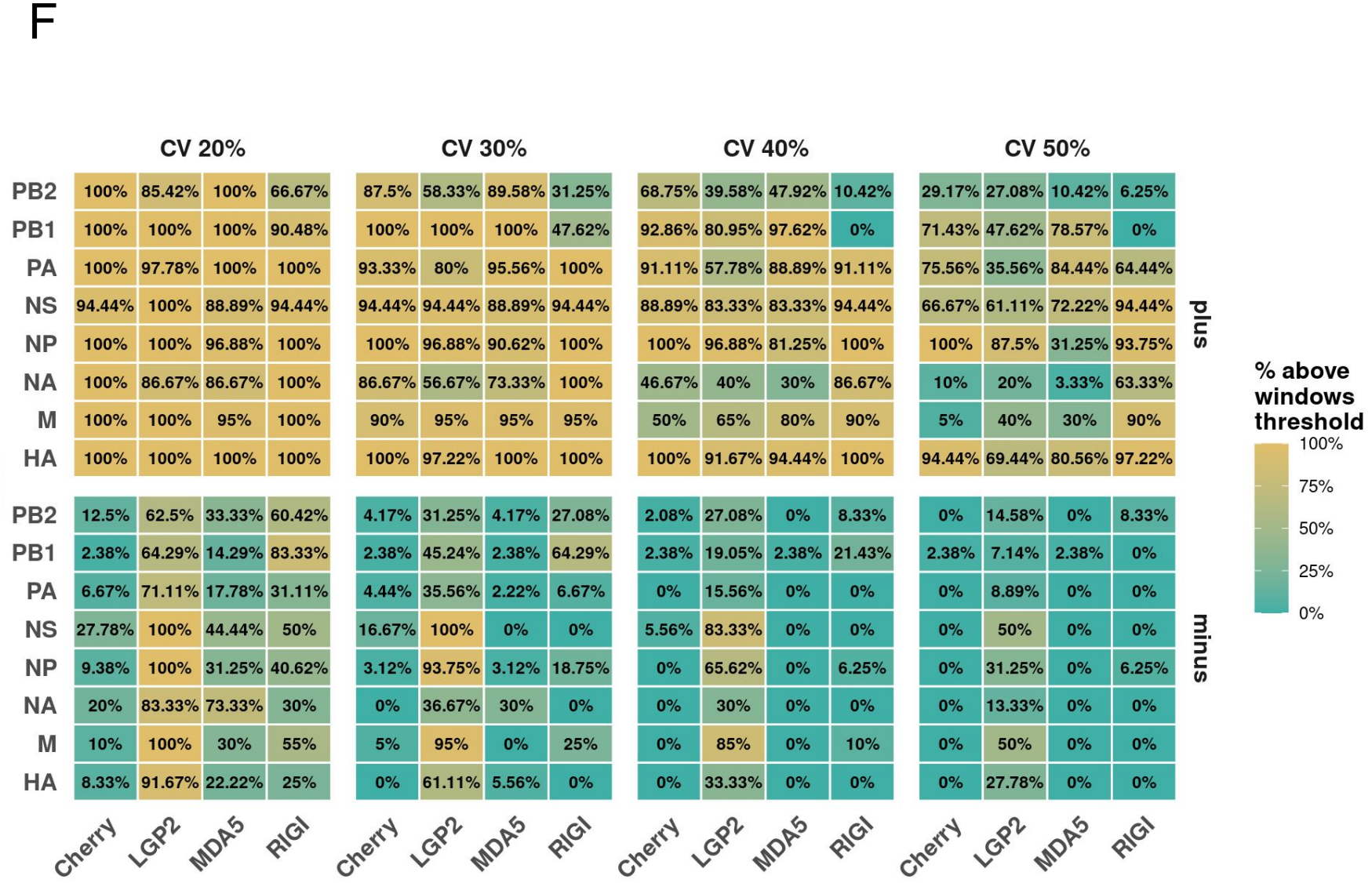
Assessment of normalisation strategy, strand independence, and replicate variability effect on RLR binding score. **(A)** Distribution of read counts for total and bead RNA samples per strand calculated: by genomic positions (left), aggregated into 100 nt windows (middle), and by 100 nt windows after TMM normalisation (right). Each box represents one sample, coloured by library size (number of reads mapped to the viral genome); coloured squares below each group indicate cell line (mCherry, LGP2, MDA5, RIG-I). **(B, C)** RLR binding profiles obtained using TMM normalisation applied jointly across both strands **(B)** or independently to each strand **(C)**. Solid lines represent the mean RLR binding score across the three biological replicates per window; shaded areas indicate the min-max range. Lines are coloured by cell line (mCherry, LGP2, MDA5, RIG-I). **(D, E)** Bead vs total coverage ratio along the concatenated viral genome, using joint **(D)** or per-strand **(E)** TMM normalisation. Colours indicate cell lines and line types replicates. **(F)** Proportion of windows exceeding four thresholds of coefficient of variation (CV) from 20 to 50%, for each segment, cell lines, and strand. Turquoise indicates low percentages of windows exceeding the threshold, while beige indicates high percentages of windows with high variability.

**Supplementary Figure 3.**
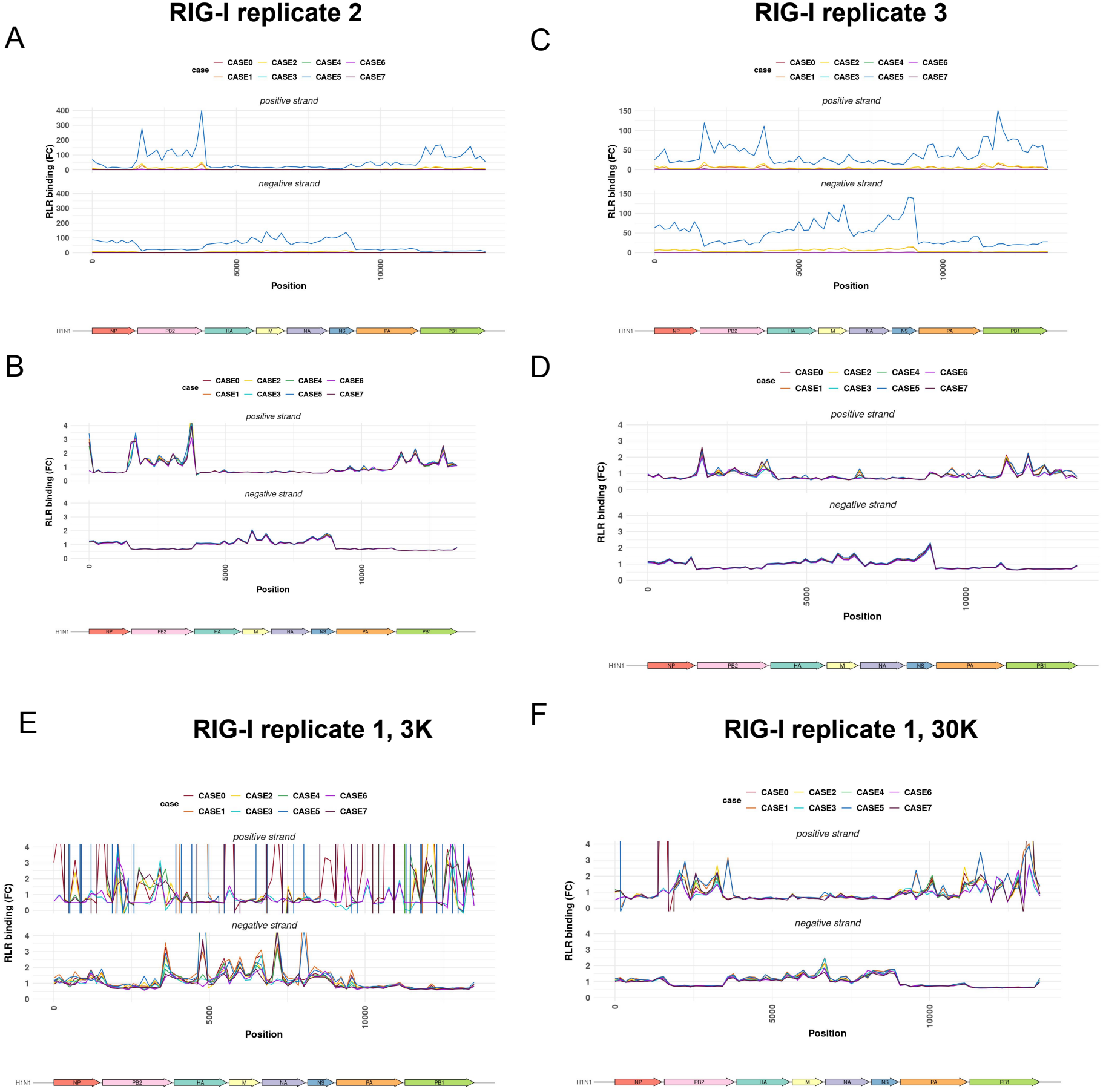
Validation of normalisation robustness across RIG-I replicates and sequencing depths. RLR binding profiles for RIG-I replicates 2 **(A,B)** and 3 **(C,D)** across the eight predefined imbalance scenarios. Binding profiles were calculated with the initial **(A,C)** and the refined method **(B,D)**, using a sliding window of 100 nt and a step size of 100 nt. **(E, F)** RLR binding profiles for RIG-I across the eight predefined imbalance scenarios comparing library size imbalance between 3M reads and 3K reads **(E)** or 30K reads **(F)**, instead of 300K. Binding profiles are calculated using only the refined method.

**Supplementary Figure 4.**
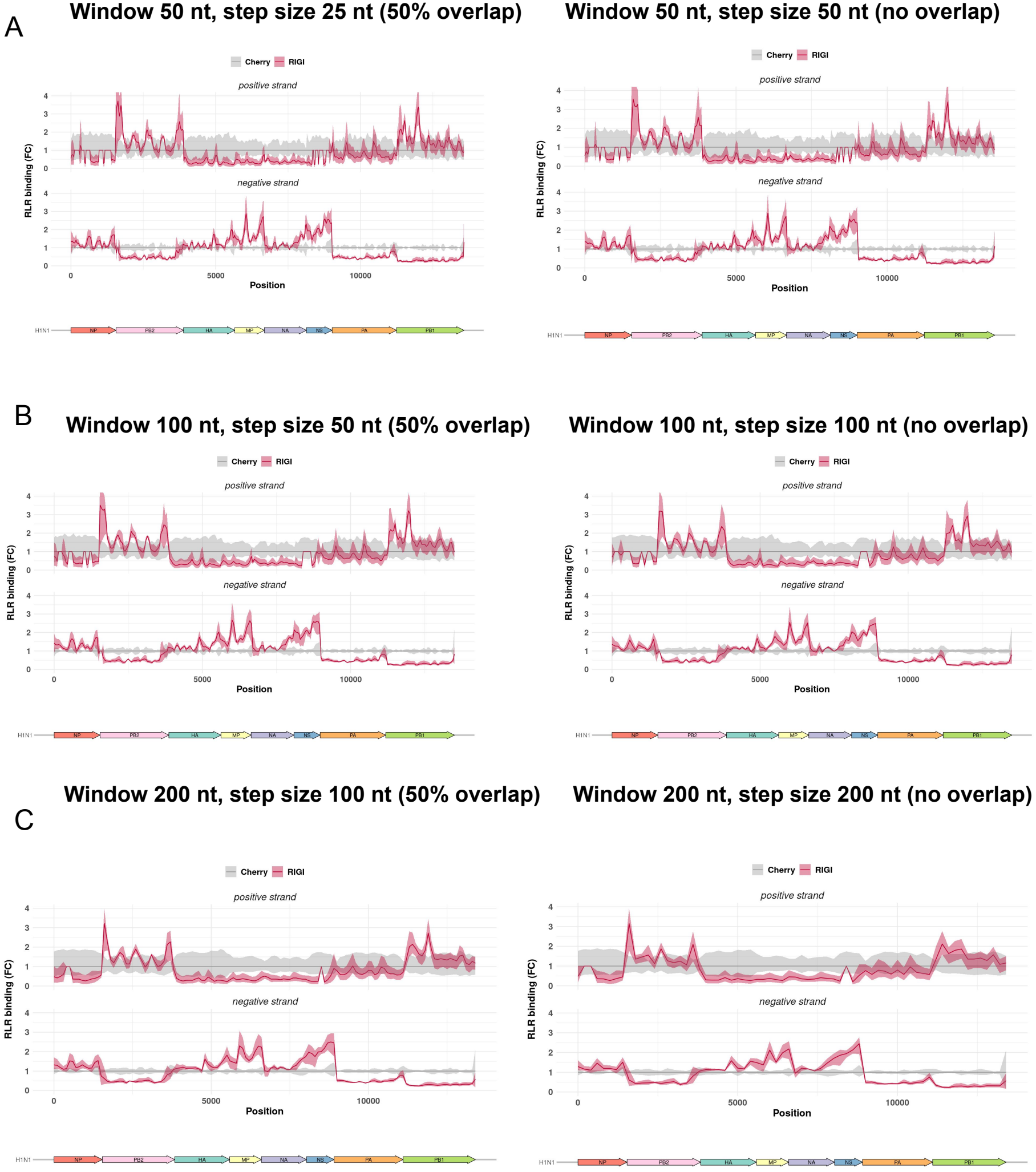
Impact of sliding window and step size on RLR binding score. (A-C) RLR binding profiles for RIG-I and mCherry (non specific binding control), calculated using the refined normalisation method by varying window and step size, without applying the CV filtering. **(A)** Window size of 50 nt, with a step size of 25 nt (left, 50% overlap) or 50 nt (right, no overlap). **(B)** Window size of 100 nt, with a step size of 50 nt (left, 50% overlap) or 100 nt (right, no overlap). **(C)** Window size of 200 nt, with a step size of 100 nt (left, 50% overlap) or 200 nt (right, no overlap).

## References

1. Sadeem Ahmad, Tao Zou, Jihee Hwang, Linlin Zhao, Xi Wang, Anton Davydenko, Ilana Buchumenski, Patrick Zhuang, Alyssa R. Fishbein, Diego Capcha-Rodriguez, Aaron Orgel, Erez Y. Levanon, Sua Myong, James Chou, Matthew Meyerson, and Sun Hur. PACT prevents aberrant activation of PKR by endogenous dsRNA without sequestration. Nature Communications, 16(1):3325, April 2025. ISSN 2041-1723. doi: 10.1038/s41467-025-58433-x. URL https://www.nature.com/articles/s41467-025-58433-x.

2. Subramanian S. Ajay, Stephen C.J. Parker, Hatice Ozel Abaan, Karin V. Fuentes Fajardo, and Elliott H. Margulies. Accurate and comprehensive sequencing of personal genomes. Genome Research, 21(9):1498—1505, September 2011. ISSN 1088-9051. doi: 10.1101/gr.123638.111. URL http://genone.cshlp.org/lookup/doi/10.1101/gr.123638.111.

3. Wahiba Aouadi, Valérie Najburg, Rachel Legendre, Hugo Varet, Lauriane Kergoat, Frédéric Tangy, Florence Larrous, Anastassia V. Komarova, and Hervé Bourhy. Comparative analysis of rabies pathogenic and vaccine strains detection by RIG-I-like receptors. Microbes and Infection, 26(4):105321, May 2024. ISSN 12864579. doi: 10.1016/j.micinf.2024.105321. URL https://linkinghub.elsevier.con/retrieve/pii/S1286457924000418.

4. Alina Baum, Ravi Sachidanandam, and Adolfo Garcia-Sastre. Preference of RIG-I for short viral RNA molecules in infected cells revealed by next-generation sequencing. Proceedings of the National Academy of Sciences, 107(37):16303—16308, September 2010. ISSN 0027-8424, 1091-6490. doi: 10.1073/pnas.1005077107. URL https://pnas.org/doi/full/10.1073/pnas.1005077107.

5. Annie M. Bruns and Curt M. Horvath. LGP2 synergy with MDA5 in RLR-mediated RNA recognition and antiviral signaling. Cytokine, 74(2):198—206, August 2015. ISSN 10434666. doi: 10.1016/j.cyto.2015.02.010. URL https://linkinghub.elsevier.con/retrieve/pii/S1043466615000691.

6. Maxime Chazal, Guillaume Beauclair, Ségolène Gracias, Valérie Najburg, Etienne Simon-Lorière, Frédéric Tangy, Anastassia V. Komarova, and Nolwenn Jouvenet. RIG-I Recognizes the 5 Region of Dengue and Zika Virus Genomes. Cell Reports, 24(2):320—328, July 2018. ISSN 22111247. doi: 10.1016/j.celrep.2018.06.047. URL https://linkinghub.elsevier.con/retrieve/pii/S2211124718309574.

7. Yunshun Chen, Lizhong Chen, Aaron T L Lun, Pedro L Baldoni, and Gordon K Smyth. edgeR v4: powerful differential analysis of sequencing data with expanded functionality and improved support for small counts and larger datasets. Nucleic Acids Research, 53(2): gkaf018, January 2025. ISSN 0305-1048, 1362-4962. doi: 10.1093/nar/gkaf018. URL https://acadenic.oup.con/nar/article/doi/10.1093/nar/gkaf018/7973897.

8. Julia Cieslicka, Karolina Pianka, Karolina Drazkowska, and Pawel J. Sikorski. Sensing of double-stranded RNA in human cells: molecular mechanisms and cellular consequences. Biochemical Society Transactions, 54(3):299—316, March 2026. ISSN 0300-5127, 1470-8752. doi: 10.1042/BST20250259. URL https://portlandpress.con/biochensoctrans/article/54/3/299/237350/Sensing-of-double-stranded-RNA-in-hunan-cells.

9. Safia Deddouche, Delphine Goubau, Jan Rehwinkel, Probir Chakravarty, Sharmin Begum, Pierre V Maillard, Annabel Borg, Nik Matthews, Qian Feng, Frank J M Van Kuppeveld, and Caetano Reis E Sousa. Identification of an LGP2-associated MDA5 agonist in picornavirus-infected cells. eLife, 3:e01535, February 2014. ISSN 2050-084X. doi: 10.7554/eLife.01535. URL https://elifesciences.org/articles/01535.

10. M.-A. Dillies, A. Rau, J. Aubert, C. Hennequet-Antier, M. Jeanmougin, N. Servant, C. Keime, G. Marot, D. Castel, J. Estelle, G. Guernec, B. Jagla, L. Jouneau, D. Laloe, C. Le Gall, B. Schaeffer, S. Le Crom, M. Guedj, F. Jaffrezic, and on behalf of The French StatOmique Consortium. A comprehensive evaluation of normalization methods for Illumina high-throughput RNA sequencing data analysis. Briefings in Bioinformatics, 14(6):671—683, November 2013. ISSN 1467-5463, 1477-4054. doi: 10.1093/bib/bbs046. URL https://academic.oup.com/bib/article-lookup/doi/10.1093/bib/bbs046.

11. Veit Hornung, Jana Ellegast, Sarah Kim, Krzysztof Brzózka, Andreas Jung, Hiroki Kato, Hendrik Poeck, Shizuo Akira, Karl-Klaus Conzelmann, Martin Schlee, Stefan Endres, and Gunther Hartmann. 5’-Triphosphate RNA Is the Ligand for RIG-I. Science, 314(5801):994—997, November 2006. ISSN 0036-8075, 1095-9203. doi: 10.1126/science.1132505. URL https://www.science.org/doi/10.1126/science.1132505.

12. Lichun Jiang, Felix Schlesinger, Carrie A. Davis, Yu Zhang, Renhua Li, Marc Salit, Thomas R. Gingeras, and Brian Oliver. Synthetic spike-in standards for RNA-seq experiments. Genome Research, 21(9):1543—1551, September 2011. ISSN 1088-9051. doi: 10.1101/gr.121095.111. URL http://genome.cshlp.org/lookup/doi/10.1101/gr.121095.111.

13. Zhimin Jiang, Fanhua Wei, Yuying Zhang, Tong Wang, Weihua Gao, Shufang Yu, Honglei Sun, Juan Pu, Yipeng Sun, Mingyang Wang, Qi Tong, Chengjiang Gao, Kin-Chow Chang, and Jinhua Liu. IFI16 directly senses viral RNA and enhances RIG-I transcription and activation to restrict influenza virus infection. Nature Microbiology, 6(7):932—945, May 2021. ISSN 2058-5276. doi: 10.1038/s41564-021-00907-x. URL https://www.nature.com/articles/s41564-021-00907-x.

14. Dacquin M. Kasumba and Nathalie Grandvaux. Therapeutic Targeting of RIG-I and MDA5 Might Not Lead to the Same Rome. Trends in Pharmacological Sciences, 40(2):116—127, February 2019. ISSN 01656147. doi: 10.1016/j.tips.2018.12.003. URL https://linkinghub.elsevier.com/retrieve/pii/S0165614718302281.

15. Johannes Köster and Sven Rahmann. Snakemake—a scalable bioinformatics workflow engine. Bioinformatics, 28(19):2520—2522, 2012. doi: 10.1093/bioinformatics/bts480.

16. Nina Kurihara, Yukari Isayama, Jiayan Zhang, Takashi Yamashita, Kentaro Awaji, Yukiko Ito, Ayumi Yoshizaki, Takahisa Kouwaki, Hiroyuki Oshiumi, Hiroshi Nishimasu, Mikihiro Shibata, Osamu Nureki, and Kazuki Kato. Molecular mechanism of MDA5 nucleation and filament formation by LGP2. Molecular Cell, 86(4):707—721.e5, February 2026. ISSN 10972765. doi: 10.1016/j.molcel.2025.12.019. URL https://linkinghub.elsevier.con/retrieve/pii/S1097276525010172.

17. Ben Langmead and Steven L Salzberg. Fast gapped-read alignment with bowtie 2. Nature Methods, 9(4):357—359, 2012. doi: 10.1038/nmeth.1923.

18. Michael I Love, Wolfgang Huber, and Simon Anders. Moderated estimation of fold change and dispersion for rna-seq data with deseq2. Genome Biology, 15(12):550, 2014. doi: 10.1186/s13059-014-0550-8.

19. Marcel Martin. Cutadapt removes adapter sequences from high-throughput sequencing reads. EMBnet. journal, 17(1):10—12, 2011. doi: 10.14806/ej.17.1.200.

20. Kodie Noy, Rachel Legendre, Séverine Croze, Valérie Najburg, Romane Fernandez, Julie Lu-cifora, Joel Lachuer, Sylvain Baize, Anastassia V. Komarova, and Mathieu Mateo. Lassa and Mopeia viruses produce different RIG-I-activating RNA in the absence of a functional viral exoribonuclease domain. Journal of Virology, 100(6):e02110—25, June 2026. ISSN 0022-538X, 1098-5514. doi: 10.1128/jvi.02110-25. URL https://journals.asn.org/doi/10.1128/jvi.02110-25.

21. Alessandro Pagliuso, To Nam Tham, Eric Allemand, Stevens Robertin, Bruno Dupuy, Quentin Bertrand, Christophe Bécavin, Mikael Koutero, Valérie Najburg, Marie-Anne Nahori, Frédéric Tangy, Fabrizia Stavru, Sergey Bessonov, Andréa Dessen, Christian Muchardt, Alice Lebreton, Anastassia V. Komarova, and Pascale Cossart. An RNA-Binding Protein Secreted by a Bacterial Pathogen Modulates RIG-I Signaling. Cell Host & Microbe, 26(6): 823—835.e11, December 2019. ISSN 19313128. doi: 10.1016/j.chom.2019.10.004. URL https://linkinghub.elsevier.con/retrieve/pii/S1931312819305281.

22. Lukas Paul, Petra Kubala, Gudrun Horner, Michael Ante, Igor Holländer, Seitz Alexander, and Torsten Reda. SIRVs: Spike-In RNA Variants as External Isoform Controls in RNA-Sequencing, October 2016. URL http://biorxiv.org/lookup/doi/10.1101/080747.

23. Andreas Pichlmair, Oliver Schulz, Choon Ping Tan, Tanja I. Näslund, Peter Liljeström, Friedemann Weber, and Caetano Reis E Sousa. RIG-I-Mediated Antiviral Responses to Single-Stranded RNA Bearing 5’-Phosphates. Science, 314(5801):997—1001, November 2006. ISSN 0036-8075, 1095-9203. doi: 10.1126/science.1132998. URL https://www.science.org/doi/10.1126/science.1132998.

24. Diana A. Pippig, Johannes C. Hellmuth, Sheng Cui, Axel Kirchhofer, Katja Lammens, Alfred Lammens, Andreas Schmidt, Simon Rothenfusser, and Karl-Peter Hopfner. The regulatory domain of the RIG-I family ATPase LGP2 senses double-stranded RNA. Nucleic Acids Research, 37(6):2014—2025, April 2009. ISSN 0305-1048, 1362-4962. doi: 10.1093/nar/gkp059. URL https://acadenic.oup.con/nar/article-lookup/doi/10.1093/nar/gkp059.

25. Aaron R Quinlan and Ira M Hall. Bedtools: a flexible suite of utilities for comparing genomic features. Bioinformatics, 26(6):841—842, 2010. doi: 10.1093/bioinformatics/btq033.

26. Jan Rehwinkel, Choon Ping Tan, Delphine Goubau, Oliver Schulz, Andreas Pichlmair, Katja Bier, Nicole Robb, Frank Vreede, Wendy Barclay, Ervin Fodor, and Caetano Reis E Sousa. RIG-I Detects Viral Genomic RNA during Negative-Strand RNA Virus Infection. Cell, 140(3):397—408, February 2010. ISSN 00928674. doi: 10.1016/j.cell.2010.01.020. URL https://linkinghub.elsevier.com/retrieve/pii/S0092867410000218.

27. Mark D Robinson and Alicia Oshlack. A scaling normalization method for differential expression analysis of RNA-seq data. Genome Biology, 11(3):R25, March 2010. ISSN 1474-760X. doi: 10.1186/gb-2010-11-3-r25. URL https://genomebiology.biomedcentral.com/articles/10.1186/gb-2010-11-3-r25.

28. Simon Runge, Konstantin M. J. Sparrer, Charlotte Lässig, Katharina Hembach, Alina Baum, Adolfo García-Sastre, Johannes Söding, Karl-Klaus Conzelmann, and Karl-Peter Hopfner. In Vivo Ligands of MDA5 and RIG-I in Measles Virus-Infected Cells. PLoS Pathogens, 10(4):e1004081, April 2014. ISSN 1553-7374. doi: 10.1371/journal.ppat.1004081. URL https://dx.plos.org/10.1371/journal.ppat.1004081.

29. Raul Y Sanchez David, Chantal Combredet, Odile Sismeiro, Marie-Agnès Dillies, Bernd Jagla, Jean-Yves Coppée, Marie Mura, Mathilde Guerbois Galla, Philippe Despres, Frédéric Tangy, and Anastassia V Komarova. Comparative analysis of viral RNA signatures on different RIG-I-like receptors. eLife, 5:e11275, March 2016. ISSN 2050-084X. doi: 10.7554/eLife.11275. URL https://elifesciences.org/articles/11275.

30. Raul Y. Sanchez David, Chantal Combredet, Valérie Najburg, Gael A. Millot, Guillaume Beauclair, Benno Schwikowski, Thibaut Léger, Jean-Michel Camadro, Yves Jacob, Jacques Bellalou, Nolwenn Jouvenet, Frédéric Tangy, and Anastassia V. Komarova. LGP2 binds to PACT to regulate RIG-I— and MDA5-mediated antiviral responses. Science Signaling, 12(601): eaar3993, October 2019. ISSN 1945-0877, 1937-9145. doi: 10.1126/scisignal.aar3993. URL https://www.science.org/doi/10.1126/scisignal.aar3993.

31. Takashi Satoh, Hiroki Kato, Yutaro Kumagai, Mitsutoshi Yoneyama, Shintaro Sato, Kazufumi Matsushita, Tohru Tsujimura, Takashi Fujita, Shizuo Akira, and Osamu Takeuchi. LGP2 is a positive regulator of RIG-I— and MDA5-mediated antiviral responses. Proceedings of the National Academy of Sciences, 107(4):1512—1517, January 2010. ISSN 0027-8424, 1091-6490. doi: 10.1073/pnas.0912986107. URL https://pnas.org/doi/full/10.1073/pnas.0912986107.

32. Martin Schlee and Gunther Hartmann. Discriminating self from non-self in nucleic acid sensing. Nature Reviews Immunology, 16(9):566—580, September 2016. ISSN 1474-1733, 1474-1741. doi: 10.1038/nri.2016.78. URL https://www.nature.com/articles/nri.2016.78.

33. Nicolas Vabret, Valérie Najburg, Alexander Solovyov, Ramya Gopal, Christopher McClain, Petr Šulc, Sreekumar Balan, Yannis Rahou, Guillaume Beauclair, Maxime Chazal, Hugo Varet, Rachel Legendre, Odile Sismeiro, Raul Y. Sanchez David, Lise Chauveau, Nolwenn Jouvenet, Martin Markowitz, Sylvie Van Der Werf, Olivier Schwartz, Frédéric Tangy, Nina Bhardwaj, Benjamin D. Greenbaum, and Anastassia V. Komarova. Y RNAs are conserved endogenous RIG-I ligands across RNA virus infection and are targeted by HIV-1. iScience, 25(7):104599, July 2022. ISSN 25890042. doi: 10.1016/j.isci.2022.104599. URL https://linkinghub.elsevier.com/retrieve/pii/S2589004222008719.

34. Mariska Van Huizen and Michaela U. Gack. The RIG-I-like receptor family of immune proteins. Molecular Cell, 85(20):3793—3806, October 2025. ISSN 10972765. doi: 10.1016/j.molcel.2025.09.008. URL https://linkinghub.elsevier.com/retrieve/pii/S109727652500749X.

35. Mitsutoshi Yoneyama, Hiroki Kato, and Takashi Fujita. Physiological functions of RIG-I-like receptors. Immunity, 57(4):731—751, April 2024. ISSN 10747613. doi: 10.1016/j.immuni.2024.03.003. URL https://linkinghub.elsevier.com/retrieve/pii/S1074761324001213.

36. Achim Zeileis and Gabor Grothendieck. zoo: S3 infrastructure for regular and irregular time series. Journal of Statistical Software, 14(6):1—27, 2005. doi: 10.18637/jss.v014.i06.

37. Deniz Üresin, Rachel Legendre, Camille Cassonnet, Sinem Caglar, Valérie Najburg, Yannis Rahou, Aleksandr Barinov, Virginie Marchand, Frederic Bonhomme, Régis Grailhe, Marcel Hollenstein, Yuri Motorin, Caroline Demeret, Sylvie Van Der Werf, and Anastassia V. Komarova. Viral and host RLR ligands and role of m5C modification in innate immune response to influenza virus. Cell Reports, 45(12):118359, December 2026. ISSN 22111247. doi: 10.1016/j.celrep.2026.118359. URL https://linkinghub.elsevier.com/retrieve/pii/S2211124726014385.

